# Comparison of Classical and Quantum Kernels in SVM for Classifying Affinity Scores of 9-mer Peptides to an Immune Receptor

**DOI:** 10.64898/2026.12.11.773057

**Authors:** Luis Pablo Gonzalez Dominguez, Zahed Khatooni, Heather L. Wilson, Gordon Broderick, Steven Rayan

## Abstract

Selecting vaccine antigens against rapidly mutating pathogens requires deciding which peptides are worth testing, but high-fidelity molecular docking is expensive, requiring more than 48 hours of high-performance computing per peptide. A classifier that screens out unlikely binders could reduce the number of docking runs. Here we ask whether support vector machines (SVMs) with simulated quantum fidelity kernels, with (ZZFeatureMap) or without (ZFeatureMap) entanglement, classify affinity scores better than classical linear, polynomial, and RBF kernels. We use 80 9-mer epitopes from the Porcine Reproductive and Respiratory Syndrome Virus (PRRSV), docked against the swine MHC class I molecule SLA-1*04:01:01 and labelled “strong” or “weak” by thresholding their affinity score. All models are evaluated with repeated nested cross-validation, in which the peptide representation is selected inside the inner loop and peptides with similar sequences are kept together, and uncertainty is quantified with the Nadeau–Bengio correction and a group bootstrap. The choice of representation mattered more than the choice of kernel: the five-dimensional mean z-scale was selected in 99–100% of outer folds, yielding balanced accuracies of 0.78–0.83 against 0.50 for a majority-class baseline. No quantum kernel was detectably different from a classical one, including when the training set was reduced to as few as 16 peptides. Diagnostic experiments indicate that amino-acid composition carries most of the learnable signal in this dataset, although positional information cannot be ruled out with only 80 peptides. All quantum kernels were simulated without noise, and we make no claim of quantum advantage.

**Note on Authorship:** LPGD, GB, and SR are the corresponding authors. During the research and preparation of this manuscript, GB and SR served equally as co-supervisors of LPGD. All authors have contributed equally to the research presented in the manuscript.

## 1 Introduction

Selecting vaccine antigens against a rapidly mutating pathogen such as Porcine Reproductive and Respiratory Syndrome virus (PRRSV) [1] requires deciding which peptides from a large candidate pool are worth testing. High-fidelity molecular docking can estimate how strongly a candidate 9-mer binds a receptor, but it is expensive: in the dataset studied here, each docking score required more than 48 hours of high-performance computing [2]. A classifier that screens out candidates unlikely to bind strongly would therefore reduce the number of docking runs needed. The dataset, generated at VIDO by Z. Khatooni and H. L. Wilson, consists of 80 examples of 9-mer epitopes from the PRRSV proteome, docked against SLA-1*04:01:01, a swine MHC class I molecule that is highly prevalent in all pig breeds [3].

Each peptide is labelled “strong” or “weak” by thresholding its affinity score. The same dataset has previously been used to study hybrid quantum neural networks and active learning [4, 2].

Support vector machines (SVMs) [5] classify by finding a maximum-margin separating hyperplane in a feature space defined implicitly by a kernel function. Because the trained model depends on the data only through the *m* × *m* Gram matrix of pairwise kernel values, where *m* is the number of training examples. SVMs remain practical for small datasets such as ours.A quantum kernel replaces the classical kernel with the fidelity between two quantum states prepared by a feature map *ϕ*, *K*(*x, x^′^*) = |⟨*ϕ*(*x^′^*)|*ϕ*(*x*)⟩|^2^ [6]. Provable quantum speed-ups in supervised learning exist for specially constructed problems [7], but whether they extend to real biological data is an open question. Quantum kernels can also lose their usefulness through exponential concentration [8], depend strongly on whether their inductive bias matches the data [9], and, once their bandwidth is tuned, can closely resemble classical RBF kernels [10, 11]. Quantum SVMs have been applied to epitope prediction before: Hwang et al. [12] compared quantum SVMs with variational quantum classifiers for B-cell epitope prediction in vaccine design. Here we ask a narrower question: on this dataset, does a simulated quantum-kernel SVM, using a feature map with entanglement (ZZFeatureMap) or without it (ZFeatureMap), classify affinity scores better than classical linear, polynomial, and RBF kernels?

We used the amino-acid z-scales [13], which describe each amino acid by five principal-component descriptors (z_1_–z_5_) derived from 26 physicochemical properties. A 9-mer then yields 9 × 5 = 45 values. This is large relative to 80 peptides (only 64 per training fold, under the nested cross-validation scheme described below) and too large to encode one feature per qubit in a statevector simulation, where roughly 20 qubits is the practical limit. We therefore compared four families of representations:

- Biological scales that map each amino acid to a single value: the Hopp–Woods, Kyte–Doolittle, and Fauchère–Pliska scales [14, 15, 16, 17];
- Reductions of the z-scale values that preserve positional information: the first z-value, a one-dimensional PCA projection of the z-scales, and the Euclidean and Mahalanobis distances to the centroid of the z-scale space [13];
- Classical-only benchmarks: one-hot encoding, the full 45 z-values [13], and the 20-dimensional amino-acid frequency vector;
- Order-independent (pooled) summaries of the full 45 z-values: the mean z-scale representation *z̅*, a five-dimensional whole-peptide descriptor that has been used in existing peptide-property software [18, 17].

The mean z-scale has a simple interpretation. Writing *f_a_* for the frequency of amino acid *a* in the peptide, *z̅* = Σ*_a_ f_a_ z*(*a*), so *z̅* is a five-dimensional linear projection of the peptide’s amino-acid composition. It depends on which residues occur and how often, but not on where they occur.

We evaluated all models with repeated nested cross-validation (five outer folds repeated twenty times, four inner folds), with sequence-similarity groups kept intact across training and test folds and the representation chosen inside the inner loop, so that no outer test fold influences any selection [19]. Accuracy, balanced accuracy, mean Matthews correlation coefficient (MCC), mean sensitivity, and mean specificity were calculated. Uncertainty in model differences was estimated with the Nadeau–Bengio correction [20] and with a group bootstrap. Three findings emerge. First, when *z̅* competed against the positional encodings, it was selected in 99–100% of outer folds for every model, and the resulting balanced accuracies were roughly 0.78–0.83, against 0.50 for a majority-class baseline. Second, no comparison between a quantum and a classical kernel, nor between the two quantum kernels, was significant under both corrected uncertainty estimates; we therefore report no detectable difference at this sample size, not evidence of equivalence. Third, nine diagnostic experiments indicate that *z̅* outperforms random and PCA projections of the same dimension, but cannot be distinguished from the full 45 z-values or from the 20-dimensional composition vector, and that adding anchor-position (P2, P9) features [21] or residual positional features gives no detectable improvement. These results are consistent with global amino-acid composition carrying most of the learnable signal in this dataset. They do not show that positional information is absent: with 80 peptides we may simply be unable to detect it, and a composition-preserving redocking experiment, which would separate the two explanations, requires new docking runs and was not performed. All quantum kernels are simulated classically, and several diagnostics were run only with classical kernels because of qubit and time limits; we make no claim of quantum advantage.

The remainder of the paper describes the data

## 2 The Dataset

The dataset comprises 80 examples of 9-mer epitopes from the proteome of the Porcine Reproductive and Respiratory Syndrome Virus (PRRSV), a highly mutable pathogen that significantly impacts porcine health [1]. These epitopes are characterized by their binding affinity to the SLA-1*04:01:01 immune receptor. To facilitate binary classification, an affinity score threshold was established at −77.8. Peptides exhibiting an energy magnitude equal to or higher than this threshold were labelled Strong Binders, while those below were categorized as Weak Binders.

The relevance of this classification lies in identifying the underlying molecular patterns that govern peptide–receptor stability. Given that the targeted receptor is prevalent in all pig breeds [3], the ability to accurately screen high-performing 9-mer epitopes allows a strategic focus on peptides with the highest probability of stable receptor binding. This approach would effectively reduce the response time for vaccine development and minimize the number of binding-affinity simulations needed to confirm binding with the immune receptor, which are computationally expensive and time-consuming.

## 3 Methods

Kernel methods in Support Vector Machines (SVMs) allow us to access higher-dimensional feature spaces through a feature map, in which initially highly complex patterns in our training dataset become easier to identify, making it possible to analyze datasets that would otherwise be too complex. Classical kernel methods excel at recognizing patterns common in the classical computing framework. However, they may struggle with highly complex, non-intuitive patterns outside of this framework [22]. Quantum kernels, on the other hand, aim to exploit highly interconnected and complex feature maps facilitated by a quantum processor. It is expected that these quantum kernels may offer an advantage over classical kernels, as they could access Hilbert spaces that are significantly more complex than those reachable by classical machines. As feature maps become more intricate and entangled, the function spaces they span grow commensurately in complexity. In particular, it has been proposed that, through superposition and entanglement, quantum feature maps may achieve a higher degree of correlation between data points [7]. This would create a more complex feature space in which global correlations and nontrivial structures can be foregrounded by the SVM.

In this work, we ask whether quantum kernels offer any benefit for binary classification via QSVM on a small biological dataset.

However, classification is not the sole application for these methods. Quantum kernel methods have shown promising results in Gaussian Process Regression (GPR) for Bayesian optimization. As demonstrated in [23], quantum Bayesian optimization has been benchmarked against its classical counterparts, showing that the quantum version can match classical performance in specific regimes. Furthermore, quantum Gaussian processes can serve as effective surrogate models for Bayesian optimization, a task that relies critically on the precise estimation of the model’s variance [23]. Such results suggest that quantum kernels can be competitive with classical ones in specific regimes, which motivates testing whether the same holds for biological classification problems such as ours.

## 4 Peptide Representations

When constructing the SVM to predict the binding class of the affinity scores, we encountered a difficult problem: how do we transform a 9-mer string of amino acids into a vector of real numbers that the SVM can read? Moreover, how do we make this vector small enough that at most 20 features are needed to express the entire 9-mer, since roughly 20 qubits is the limit of what can be simulated? We decided on four different approaches:

1. Biological scales that map each amino acid to a single value
2. Reductions of the z-scale values that preserve positional information
3. Order-independent (pooled) summaries of the nine residues
4. Classical-only benchmarks

Approach 1 refers to publicly available biological scales that relate each amino acid in the chain to a physical property of that amino acid. The scales that we used for this approach were:

- Hopp–Woods scale of hydrophilicity [14], designed to predict antigenic regions, since the epitopes recognized by the immune system tend to lie on the solvent-exposed surface of the protein;
- Kyte–Doolittle scale of hydropathy (hydrophobicity) [15], widely used to predict which protein segments are buried in the hydrophobic core or embedded in a membrane, typically to identify transmembrane domains;
- Fauchère–Pliska scale of hydrophobicity [16], derived from octanol–water partition coefficients (how much each amino acid prefers to dissolve in an organic solvent versus water); it is an alternative to Kyte–Doolittle that captures essentially the same physical property.

The reasoning behind this approach was to transform each amino acid in the 9-mers into a value of the chosen scale. All of these scales were taken from the Python library “peptides” [17].

Approach 2 is based on the z-scales [13], which describe each amino acid by five principal-component descriptors (z_1_–z_5_) derived from 26 physicochemical properties. We believed that this could be the best way to represent amino acids as real numbers, since principal component analysis is a principled mathematical summary of the 26 physicochemical properties measured in the study, instead of just one property as in approach 1. We wanted to find a summary of all of these features, since using the five z-values for each amino acid would yield 9 × 5 = 45 values, which is too many to be simulated on a simulated quantum computer.

In addition, we also wanted to find a summary that preserves the positional information of each amino acid, since we believed this to be important. We decided on the following approaches:

- Keep only the first z-value of the z-scale
- Apply PCA to the z-values to reduce them to one dimension
- Measure the Euclidean distance to a centroid of the z-scales
- Measure the Mahalanobis distance to a centroid of the z-scales

The centroid was calculated by taking the mean across all 20 amino acids for each z-value, producing five central coordinates *c*_1_*, …, c*_5_. The Euclidean distance is then computed between the z-value vector of each individual amino acid and this centroid. The Mahalanobis distance uses the same centroid but, instead of treating each z-value equally, accounts for the variance and covariance structure of the z-values via the inverse covariance matrix Σ*^−^*^1^:

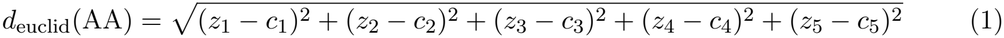

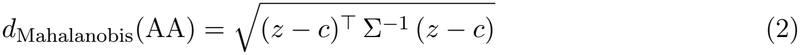

where *z* is the z-value vector of the amino acid and *c* = (*c*_1_*, …, c*_5_) is the centroid. All of these approaches had the advantage of being 9 features long, so they can be simulated on a simulated quantum computer.

Approach 3: we used the same z-scale values, but this time we computed the mean of each z-value across the peptide. This is a common method that has been used before in peptide-property software [18, 17]. In this case, the positional information is lost in exchange for *z̅* being a function of the frequency of each amino acid. Let *z*(*a*) ∈ ℝ^5^ denote the z-scale vector of amino acid *a*. For a nine-residue peptide *a*_1_ · · · *a*_9_, the mean representation is

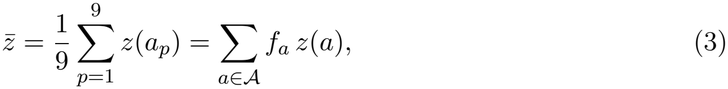

where *f_a_* is the frequency of amino acid *a* in the peptide. Thus, *z̅* is a five-dimensional linear projection of the peptide’s amino-acid composition. It depends on which residues occur and how often, but not on their order.

Approach 4: finally, we wanted to maintain classical benchmarks that give a fair comparison of how well these methods are working. These benchmarks were chosen among commonly used methods in ML. The benchmarks used were:

- Full 45 z-values vector
- One-hot encoding
- 20-dimensional amino-acid frequency vector

These representations are too large to be simulated, which is why they are classical only. Using the 8 datasets that can be simulated, we performed a preliminary run of the experiment. To account for the constraints imposed by the small dataset, uncertainty was estimated with the Nadeau–Bengio correction and a group bootstrap (described in the technical details below). During training, the machine could tune itself using the following hyperparameters:

- *C* (all kernels)
- Dataset (all kernels)
- *γ* (RBF kernel)
- *d* and *r* (polynomial kernel)
- Bandwidth (quantum kernels)
- Number of repetitions of the circuit (quantum kernels)

The dataset was treated as another hyperparameter that the machine could tune, so that the decision of which dataset to use is made inside the inner loop and we avoid data leakage [19]. In this preliminary run of the experiment, we ran the SVM with the following kernels:

- RBF kernel
- Linear kernel
- Low-degree polynomial kernel
- ZFeatureMap quantum kernel
- ZZFeatureMap quantum kernel

Each model was trained and evaluated with the nested cross-validation scheme described below, and its hyperparameters were tuned in the inner loop.

After the dataset was cleaned, we had 80 examples of 9-mer peptides. We divided these 80 examples into a nested cross-validation structure with 5 outer folds and 4 inner folds for training; the test fold, with an average of 16 examples, was never seen by the machine until the final test. We performed two sets of experiments using this format, a normal (random-split) one and a group-aware one.

## 5 Technical Details

The group-aware splits were created by treating the pairwise similarity relation between peptides (two peptides are similar if they share a common five-residue substring or are identical at 7 or more of their 9 positions) as the edge set of a graph and defining groups as its connected components, computed with a union-find (disjoint-set) data structure and independently verified against scipy.sparse.csgraph.connected_components. Overall, the similarity graph produced 56 edges, from which 43 groups were found. Of these, 25 are singletons, and the remaining 18 groups can be described as follows:

- 8 groups of 2
- 6 groups of 3
- 2 groups of 4
- 1 group of 6
- 1 group of 7

Because we are working with such a small dataset, we have to be extra strict about how we calculate our standard errors, since repeated folds share both training and test data, violating the independence assumption behind the naive standard error 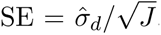. Two corrected estimators were therefore used. First, the resampled-*t* correction of Nadeau and Bengio [20], which inflates the variance of the paired fold-wise differences *d*_1_*, …, d_J_* (with mean *d̅*) to account for the overlap between training sets:

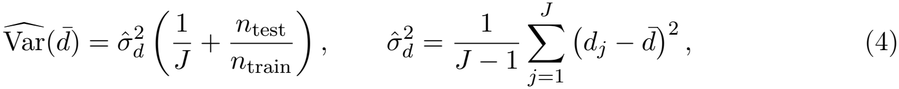

with confidence interval 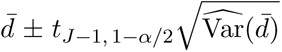. Second, a group bootstrap, in which the resampling unit is the sequence-redundancy group rather than the individual fold: out-of-fold predictions are pooled per peptide, groups are resampled with replacement, and balanced accuracy is recomputed for each resample *b* = 1*, …, B* as

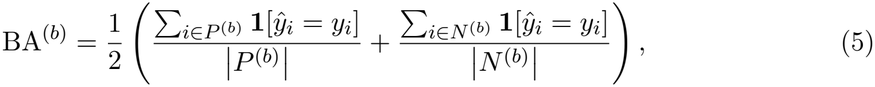

where *P* ^(^*^b^*^)^ and *N* ^(^*^b^*^)^ are the sets of positive and negative peptides in the resampled groups, and a percentile confidence interval 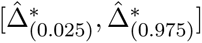 is obtained from the resampled differences 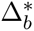 of BA^(^*^b^*^)^ between the two models being compared. We used *B* = 10,000 bootstrap resamples and a confidence level of 95%.

Every outer train/test partition was fingerprinted with a SHA-1 hash to verify that the repeated cross-validation folds correspond to genuinely distinct partitions of the data.

A duplicate/near-duplicate analysis of the pooled feature vectors was performed, using scipy.spatial.distance.pdist/squareform to compute pairwise distances between the pooled feature vectors of every pair of peptides, cross-referenced against group membership and class label.

The QSVM model was implemented using the Qiskit Machine Learning library [24]. For the classical support vector machine, the scikit-learn (version 1.7.2) implementation was used [25]. All experiments were run in a Jupyter notebook using a Python 3.12 environment with Qiskit version 1.4.5, and all of the experiments are available on our GitHub [26].

All the quantum kernels were initially calculated with Statevector.from_instruction(), but because the computation times were excessively high, a custom function, statevectors() (implemented in fastsv2.py), was introduced.

Both ZFeatureMap and ZZFeatureMap consist of a layer of Hadamard gates *H^⊗n^* followed by a purely diagonal (phase-only) unitary. Instead of simulating gate by gate, this diagonal is assembled directly from closed-form phase expressions, qubit by qubit, and evaluated with vectorized NumPy operations over every data point in the fold simultaneously, rather than one point at a time. This implementation was validated against Qiskit’s own Statevector class, matching it to within machine (floating-point) precision across all tested configurations, and against FidelityQuantumKernel.evaluate(), with a maximum difference of about 10*^−^*^12^.

Beyond correctness, it is dramatically faster, which made it possible to run experiments that would otherwise have required weeks of computation.

## 6 Experiment 1: Representation Selection

As noted before, this first preliminary experiment runs the five kernels on a nested cross-validation structure with 5 outer folds and 4 inner folds, the latter used for training and for tuning the hyperparameters. Two runs of the experiment were performed: a random-split run and a group-aware run. To measure the performance of the models, accuracy, balanced accuracy, Matthews correlation coefficient (MCC), sensitivity, and specificity were calculated. The hyperparameter tuple searched by the inner loop was (representation, *C*, and the kernel-specific hyperparameters), where representation refers to which representation of the dataset the machine prefers. This selection is performed independently for each of the five models (ZZFeatureMap, ZFeatureMap, linear, RBF, and polynomial) and independently within each of the 100 outer folds, so different models, or even the same model across different folds, may select different representations.

This allows us to see whether there is a favorite representation shared among the models, or whether the models have different favorite representations. The design used five outer folds repeated twenty times, for a total of 100 outer folds, each with four inner folds and an outer training/test split of 64 to 16 peptides on average.

### 6.1 Results of 1st experiment

The representation *z̅* was selected in 99 to 100 percent of the 100 outer folds for every one of the five models, meaning that this is the favorite representation of the 9-mers across all five models. This is interesting since it is the only representation that does not consider positional information, but, as later experiments will show, the data are consistent with positional information adding little beyond composition at this sample size, and part of the reason that this representation performs so well is that it can be written as a function of the frequency of the amino acids. Under group-aware splitting, balanced accuracies ranged from 0.78 to 0.83 across the models. Paired comparisons, computed with both the Nadeau-Bengio correction and the group bootstrap on identical outer folds, showed that almost none of the pairwise differences between models were defensible under the corrected uncertainty: across the eight paired comparisons run for this experiment, the only one whose confidence interval excluded zero under both methods simultaneously was ZZFeatureMap against the majority-class baseline. In particular, no pairwise comparison between a quantum kernel and a classical kernel, nor between the two quantum kernels themselves, was jointly significant under both corrected methods, consistent with what was already observed in the eleven-representation run. The exact experiment, as well as all the results, can be found on our GitHub [26].

**Table 1:** Selection of *z̅*, group-aware splitting (*z̅* vs. positional representations only).

| Model | Share of 100 folds selecting *z̄* |
|---|---|
| ZZFeatureMap | 100% |
| Classical RBF | 100% |
| Classical poly | 100% |
| ZFeatureMap | 99% |
| Classical linear | 99% |

**Table 2:** Nested cross-validation performance (random splits, 100 outer folds).

| Model | Accuracy | Bal. acc. | SE (bal. acc.) | MCC | Sensitivity | Specificity |
|---|---|---|---|---|---|---|
| ZZFeatureMap | 0.8063 | 0.8073 | 0.0094 | 0.6248 | 0.8068 | 0.8078 |
| ZFeatureMap | 0.8313 | 0.8319 | 0.0090 | 0.6739 | 0.8332 | 0.8306 |
| Classical linear | 0.8325 | 0.8330 | 0.0095 | 0.6767 | 0.8246 | 0.8414 |
| Classical RBF | 0.8325 | 0.8333 | 0.0091 | 0.6767 | 0.8370 | 0.8296 |
| Classical poly | 0.8444 | 0.8449 | 0.0091 | 0.6987 | 0.8407 | 0.8490 |
| Majority baseline | 0.5250 | 0.5000 | 0.0000 | 0.0000 | 0.0000 | 1.0000 |

## 7 Diagnostic Experiments

All of the diagnostic experiments were executed using only the classical models due to time constraints. All of the results can be found on GitHub [26].

1. **Composition control.** Comparison of *z̅* with the full twenty-dimensional amino-acid frequency vector. Equation 3 shows that *z̅* is a linear projection of the peptide’s amino-acid composition. We therefore compared the performance of *z̅* against the full twenty-dimensional amino-acid frequency vector. Both representations achieved high accuracy scores. *z̅* attained a higher accuracy overall, but in 5 of the 6 cases (three kernels, two interval methods—the Nadeau–Bengio correction and the group bootstrap) the confidence interval for the paired difference included zero. This indicates that the observed advantage of *z̅* is most likely attributable to sampling noise rather than to a genuine gain from the continuous z-scale values, suggesting that amino-acid composition alone already accounts for most of the predictive signal.
2. **Dimension-matched controls.** Several five-dimensional representations were introduced and compared against *z̅*, with the full 45 z-values included as an additional reference point. The representations were: a five-dimensional PCA reduction of the full 45-value representation (fitted within each training fold), and five independently seeded random five-dimensional projections. *z̅* achieved the best accuracy score overall, and beat every random projection under both the Nadeau–Bengio correction and the group bootstrap. The confidence interval was consistently in favour of *z̅* in all cases. This was not the case, however, for the comparison against the full 45 values: for both methods, the confidence interval contained both positive and negative values, so we cannot confidently claim that *z̅* is a better representation than the full 45-value table.
3. **Anchor-aware augmentation.** We hypothesized that preserving the full positional information at positions 2 and 9 could lead to better performance, since these are the two positions most important for MHC-I binding [21].The two representations were constructed as follows:

- anchor raw 15 = mean of the other seven positions + the raw position-2 vector + the raw position-9 vector. No double-counting: positions 2 and 9 appear only in their own raw form, not also folded into the mean.
- anchor residual 15 = *z̅* (all nine positions) + (position-2 minus *z̅*) + (position-9 minus *z̅*). This is a directed version of the residual test (diagnostic 4), restricted to exactly the two positions biology suggests should matter most. Overall, the two new representations performed similarly to each other, and *z̅* remained the best-performing representation in every kernel. Taken together, *z̅* outperformed both anchor-augmented representations in every kernel, with the group bootstrap supporting this consistently across all three kernels and the Nadeau–Bengio correction supporting it for the polynomial kernel specifically.
4. **Residual-feature test.** We wanted to check whether residual features improve paired out-of-fold performance, as suggested by the following model: 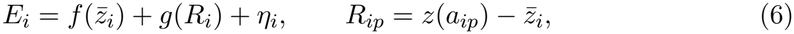 where *E_i_* is the docking energy of peptide *i*, modeled as the sum of a function *f* of the mean z-values *z̅_i_*, a function *g* of the residuals *R_i_*, which contain the position-dependent residual information, and a noise term *η_i_*. The substantive hypothesis is that *g* contributes little out-of-sample predictive information beyond *f*. We compared the performance of *z̅* against a strongly regularized model. The chosen representation was *z̅* concatenated with the residuals *R_ip_* at every position (50 features in total). The results showed that *z̅* achieved better accuracy across kernels, but again the difference was not significant with the current sample size: for every comparison, the confidence interval contained zero, so we cannot affirm that this representation is superior, even considering the higher accuracy it presented. Regarding the regularization strength selected for this 50-feature representation, a value of *C* = 0.1 was chosen the majority of the time (78 out of 100 outer folds), suggesting that the residuals may carry only a small, mostly negligible contribution: the inner loop, when free to choose how much weight to give the residual features, usually preferred to suppress them rather than exploit them.
5. **PCA/dispersion ablation.** We wanted to run the complete two-by-two comparison {raw, PCA} × {mean, mean +standard deviation}. Here, ‘raw’ means that the mean (or the mean and standard deviation) of each of the five z-scale values is computed directly over the nine residues of the peptide, giving 5 features (the mean, which is *z̅*) or 10 features (mean + standard deviation). ‘PCA’ means that the 45-dimensional table of z-scale values is instead reduced with a fold-safe PCA to 5 components (matching the raw mean) or to 10 components (matching the raw mean + standard deviation), extending the method already used in diagnostic 2. The results show that for every raw versus PCA comparison the confidence interval always excludes zero, suggesting a real advantage of the raw representations over the PCA ones. However, this pattern does not hold when comparing the two raw representations against each other: the Nadeau–Bengio interval includes zero for all three kernels, and so does the group-bootstrap interval for the linear and RBF kernels (for the polynomial kernel it only marginally excludes zero), so at the current precision we cannot distinguish whether *z̅* is a better representation than the raw mean plus standard deviation representation. This is worth noting given that *z̅* is literally contained within the mean plus standard deviation representation, as its first five components; even so, *z̅* alone does achieve a somewhat higher balanced accuracy.
6. **Pooled-vector collision analysis.** It was checked whether the winning representations, being permutation invariant, could map peptides with different sequences onto identical or near-identical feature vectors, which could place composition-duplicate peptides in both the training and test folds despite the sequence-based grouping. This was checked across the eleven candidate representations from the representation-selection experiment. Exact duplicate feature vectors were found in five of the eleven representations (including *z̅* and the Hopp–Woods scale), arising from peptides that are exact compositional permutations of each other. Near-duplicate vectors, defined as a Euclidean distance below 0.15, were found in nine of the eleven representations. In every single case, both exact and near-duplicate pairs fell within the same sequence-similarity group, so none of them could ever be split across a training and a test fold: the existing 5-mer- and identity-based grouping fully absorbs this risk. Four representations (the first z-scale, the one-dimensional PCA projection, the Fauchère–Pliska scale, and the Euclidean centroid distance) contained one near-duplicate pair with conflicting class labels, meaning two peptides with almost identical feature vectors received opposite Strong and Weak labels. Since these pairs are also contained within a single group, this does not create leakage, but it does represent an inherent noise ceiling for those specific representations that no classifier could be expected to resolve.
7. **Continuous-outcome analysis.** We wanted to predict binding energy directly, in addition to the thresholded class labels, using the mean absolute error (MAE), the root-mean-square error (RMSE), and rank correlation. The results showed that both MAE and RMSE were better (lower) for *z̅* than for the full 45-value representation, with values ranging from 6.92 to 10.97 for MAE and from 8.69 to 14.00 for RMSE across the two kernels tested. It is difficult to judge how large these differences are in an absolute sense without a reference point for what magnitude of error is chemically meaningful on this docking energy scale; based on the results reported in [2], a difference of this size seems plausible to be meaningful, though this has not been independently verified here. For predicting binding energy directly, other model families such as random forests, neural networks (NN), or quantum neural networks (QNN) may perform better than the kernel methods used in this work; however, we would have to test this directly. We predicted the continuous affinity score directly using kernel ridge regression [25] with a linear and an RBF kernel, within the same group-aware nested cross-validation used for classification (five outer folds repeated twenty times, four inner folds). The target was centered with the training mean, since kernel ridge regression has no intercept term, and the inner loop selected the regularization strength *α* ∈ {0.01, 0.1, 1, 10} (and, for the RBF kernel, *γ* ∈ {scale, 0.01, 0.1, 1}) by minimizing the mean absolute error. Both *z̅* and the full 45 z-values were evaluated. Pooling the out-of-fold predictions, *z̅* gave a lower MAE and RMSE than the full 45 z-values for both kernels (MAE 7.03 and 6.88 versus 10.90 and 8.35 for the linear and RBF kernels, respectively; RMSE 8.80 and 8.63 versus 13.67 and 10.68), and a higher Spearman rank correlation between predicted and observed scores (*ρ* = 0.81 and 0.82 versus 0.52 and 0.71). The affinity scores are unitless and range from −108.5 to −48.5 across the 80 peptides, so an MAE of about 7 corresponds to roughly 12% of the observed range. No confidence intervals were computed for these regression metrics.
8. **Learning curves or new data.** We wanted to check what the learning curve looks like for the models across the size of the dataset, specifically to test for the difference between pooled and positional representations as the training sample grows. Unfortunately, it is unfeasible to find new peptides and add them to our dataset. To still probe this effect, we instead tested it in the opposite direction: if the gap between positional and pooled representations is merely an artifact, then this artifact should grow as the training set becomes smaller. The two representations tested were *z̅* and the full 45 z-values. The results of this experiment were dependent on the kernel. For the RBF kernel, this trend appears to hold: as the training set decreases, the gap tends to grow. This pattern is not as clear for the linear kernel, where the gap behaves more erratically.
9. **Selection-aware null test.** Here we repeatedly permuted the class labels to check, for each control representation, in how many of these random permutations the resulting gap matched or exceeded the real observed gap between *z̅* and that representation. This process was repeated 1000 times. We tested *z̅* against five random projections, the PCA representation, the full 45 z-values, and the raw 20-dimensional frequency vector. The results of this experiment were that, against the five random projections and against the PCA representation, *p* was consistently low across all three kernels (individually below 0.05 in nearly every case, and below 0.02 for PCA-5 specifically), supporting a genuine advantage of *z̅* over these non-biological reductions. However, when compared against the full 45 z-value representation and the raw 20-dimensional amino-acid frequency vector, *p* ranged from 0.211 to 0.465 across all three kernels, suggesting that the difference between *z̅* and these two representations may be smaller than theorized, and potentially indistinguishable from chance at the current sample size.

**Figure 1:**
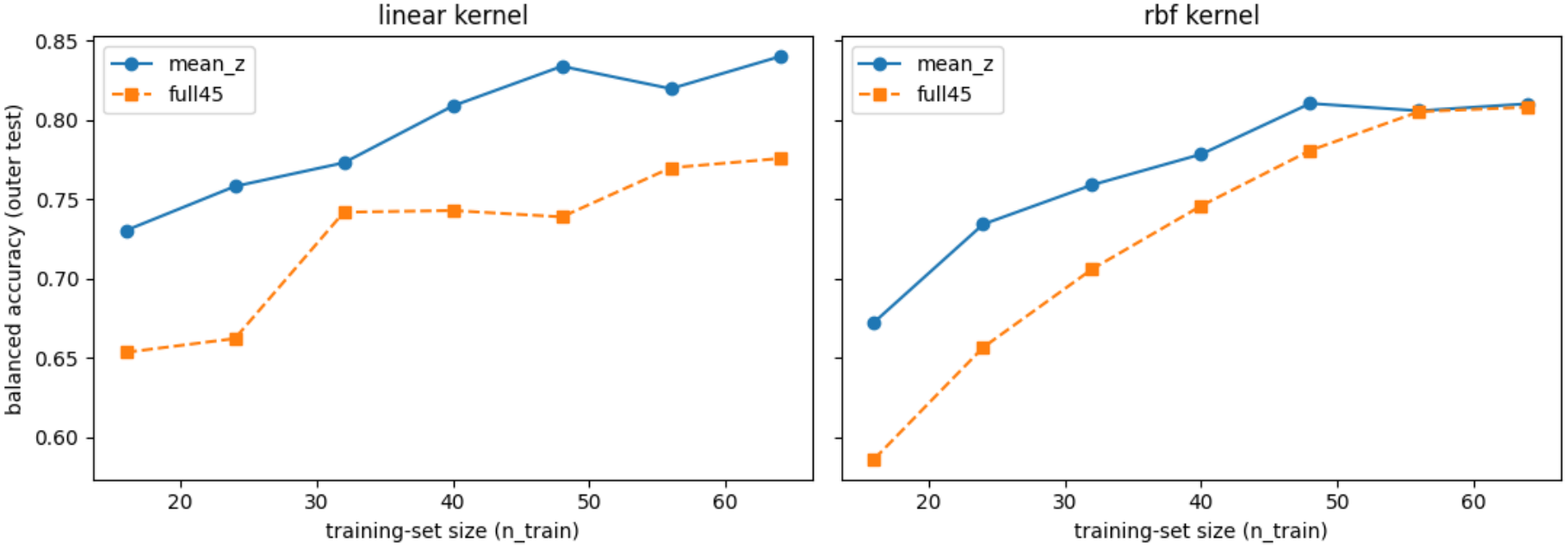
Balanced accuracy vs. training size for the linear kernel and the RBF kernel (learning-curve diagnostic).

**Figure 2:**
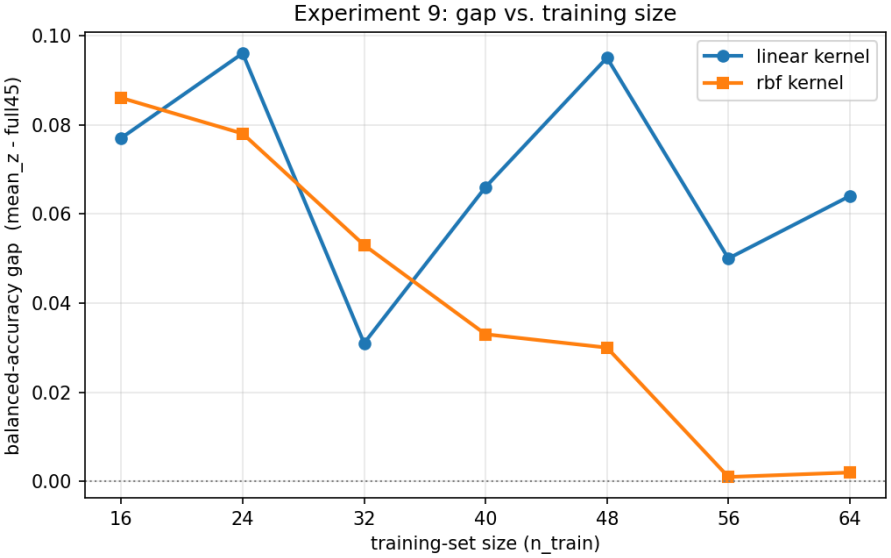
Learning curve for training sizes from 16 to 64 (learning-curve diagnostic): balanced-accuracy gap between *z̅* and the full 45 z-values.

## 8 Representation selection across training sizes

We decided to repeat the nested cross-validation experiment while varying the size of the training set. To evaluate whether more flexible kernels, such as the RBF kernel and the quantum kernels (ZFeatureMap and ZZFeatureMap), help or hurt when little training data is available: on one hand, they might learn the structure of the data from fewer examples than a linear kernel, but on the other hand, they are generally more prone to overfitting. We therefore tested whether non-linearity becomes an advantage at small *n*.

To test this, we ran the nested cross-validation again using the 8 representations used on the first experiment. The outer fold structure was not modified: it is still five outer folds repeated twenty times, where in each repetition one fold is held out as the test set and the remaining four form the outer training set (an average of 64 peptides). Outer and inner splits are group-aware, and an inner fold is only valid if it contains examples of both “Strong” and “Weak” peptides. To vary the training size, we drew from each outer training set a random, class-stratified subset of *n* peptides, with *n* ∈ {16, 24, 32, 40, 48, 56}, together with the full outer training set, which corresponds to the original experiment. The subsets are nested (the subset of 16 peptides is contained in the subset of 24, and so on) and are always drawn from the outer training set only, so the outer test fold is identical for every *n*. The inner folds are then built from these *n* peptides: they are split into four inner folds, and in turn three are used for training and one for validation to choose the hyperparameters. The model with the selected hyperparameters is refitted on the *n* peptides and evaluated once on the outer test fold.

### 8.1 Results

Although every model had a mean balanced accuracy above the majority-class baseline (0.500) at every training size, the quantum kernels did not show any advantage in this experiment: no comparison between a quantum kernel and a classical kernel was significant under both the Nadeau–Bengio and the group-bootstrap intervals, and the intervals became wider at small *n*. For every model there is a clear tendency: performance decreases as the training set shrinks. Apart from that, non-linearity did not turn out to be an advantage at small *n*: for the small training sizes, none of the non-linear kernels had a gap with respect to the linear kernel whose group-bootstrap interval was above zero.

## 9 Conclusion

The path toward achieving a definitive quantum advantage requires continued investigation into QML architectures. While this work couldn’t find any quantum advantages, we highlighted the importance of having good classification methods for small biological datasets and how to extract numerical information from strings of peptides. Here we have performed a large number of experiments, from which we can conclude that *z̅* is the best representation to test the quantum kernels, but it is not intrinsically a better representation than the full 45 z-values or the raw 20-dimensional frequency vector, and it is likely that the high accuracy of *z̅* is in large part due to the fact that it is itself a function of amino-acid frequency.

Maintaining a rigorous benchmarking process between QML models and classical baselines is essential for identifying the current weaknesses of the quantum approach. By systematically recording these benchmarks, the scientific community can track progress toward quantum advantage. Ultimately, the integration of more specialized quantum kernels, improved error-mitigation techniques, and advanced hardware will be the catalysts for realizing the full potential of quantum-enhanced immunoinformatics.

**Figure 3:**
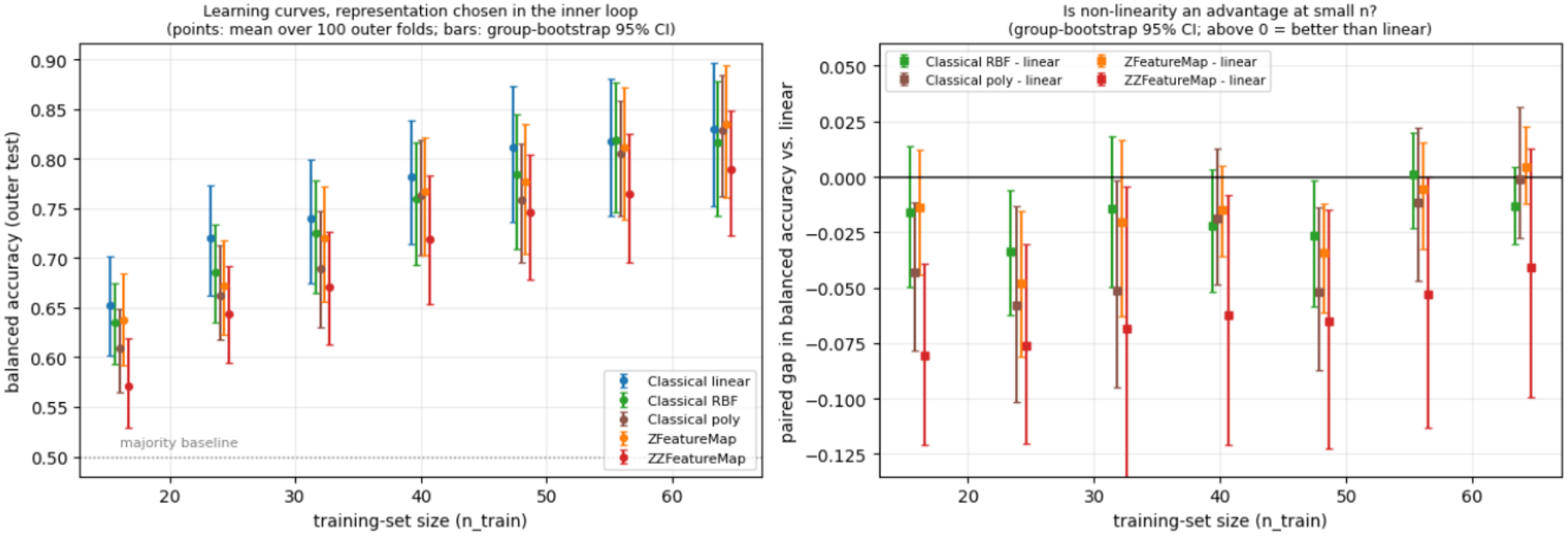
Balanced accuracy vs. training size for the five kernels, alongside group-bootstrap 95% confidence intervals.

## 10 Future Improvements

The next logical step for these experiments would be to test whether these results hold on a real NISQ quantum computer. This is challenging to demonstrate in practice, since evaluating even a single train/validation split requires computing a full Gram matrix of pairwise kernel values where each entry requires its own quantum circuit execution and each experiment must then be repeated across all outer and inner folds. Beyond the computational cost, it would also be valuable to determine whether these results hold under the added noise present on real quantum hardware, rather than only under simulated conditions. Finally, generalizing these results to other strains of different viruses could lead to stronger evidence for our findings, such as the importance of amino acid frequency over positional information for small epitope–receptor binding prediction in SVMs.

## 11 Acknowledgements

This work has been supported by the University of Saskatchewan’s Centre for Quantum Topology and Its Applications (quanTA) and by the Vaccine and Infectious Disease Organization (VIDO). VIDO receives operational funding from the Canada Foundation for Innovation (CFI) through the Major Science Initiatives Fund and from the Government of Saskatchewan through Innovation Saskatchewan and the Ministry of Agriculture. The quanTA Centre’s high-performance computational work has been advanced through a CFI John R. Evans Leaders Fund grant while access to quantum computing resources through IBM Quantum and PINQ2 has been made possible by a PrairiesCan Regional Innovation Ecosystems (RIE) contract (both awarded to SR). We thank the University of Saskatchewan Advanced Research Computing (ARC) team for their efforts and responsiveness in creating an excellent local environment for this computational work. This article is submitted with the permission of the Director of VIDO. Finally, LPGD and SR thank QAI Ventures, Quantum City Calgary, and Platform Calgary for organizing the GenQ Quantum Hackathon in October 2025, at which LPGD and SR participated as a team member and a mentor, respectively, and during which time significant progress was made on the deployment of the quantum solution in this manuscript.

